# Discovery of a cryptic species of *Pantoae* adapted to rice

**DOI:** 10.64898/2026.12.14.773753

**Authors:** Anushika Sharma, Ashish Dutta, Shourya, Prabhu B. Patil

## Abstract

*Pantoea ananatis* is a versatile bacterium of importance in agriculture, industry and medicine. The population is distributed into two clades: a minor clade, primarily associated with rice, and a major clade, term as generalist, with members isolated from diverse hosts/habitats. The members are also reported as predominant vertically transmitted core rice seed endophytes with plant growth promotion and protection functions. Hence, it is important to study the minor or specialist clade in further detail. Using high-throughput culturomics and genomics, we report an additional 27 genome sequences of *P. ananatis* from rice seeds. Further population-based genomic phylogeny and taxonomy, with additional *P. ananatis* genome sequences currently available in NCBI GenBank, show that the rice-associated or specialist clade also forms a major, distinct clade within the population, comprising 80 strains, including *P. ananatis* strains reported as vertically transmitted rice seed core endophytes. Genome sequences of all 80 strains from the specialist lineage lack the HiVir locus, further reiterating their endophytic status in contrast to the generalist major clade. Genome-based taxonomic investigation of all 80 members of the specialist clade, without exception, revealed that ANI and dDDH values are borderline with the type strain of *P. ananatis*, indicating its potential species status. More importantly, the TYGS server classified ten strains as belonging to a new species. Further pangenome analysis using PPLB26-80 as the reference strain, with type strains of *P. ananatis* and two other closely related species, revealed 833 unique genes in the reference strain, further establishing distinct species status. Further, a biochemical investigation using BIOLOG revealed a distinct profile for PPLB26-80 compared to the type strain of *P. ananatis*. Hence, based on population-level genomic phylogeny, borderline ANI/dDDH, relatively smaller genome size, and biochemical profile, we propose *Pantoea khushii* sp. nov. to the constituent members of the specialist lineage, with type strain being PPLB26-80^T^ (= MTCC14101^T^ = NCPPB 4838^T^ = ICMP 26361^T^) and NS303 (= MTCC 13957 =ICMP 26091 = NCPPB 4839) being another representative strain of the species. Typing is a cornerstone of pathogen management. Our previous work on *Xanthomonas sontii*, together with our current findings on *P. khushii*, highlights the critical importance of high-resolution typing even for key commensals of a host microbiome.

## Introduction

*Pantoea ananatis* is a versatile bacterium inhabiting remarkably diverse ecological niches. First isolated from fruitlet rot in pineapple, members of this species have been recovered from other diverse plants, insects, animals, humans, as well as aquatic and terrestrial environments, reflecting a flexible, host-associated lifestyle that includes mutualistic, pathogenic and saprophytic behaviors (1, 2). Most commonly found to be associated with plants where it occurs as epiphytes, endophytes, pathogens or plant growth promoting bacteria (2, 3). Among its plant hosts, Rice (*Oryza sativa*) is a major global staple crop that feeds nearly half of the world’s people and serves as a model system for studying host-microbe interactions (4, 5). Although *P. ananatis is* reported from many diverse habitats, its association with rice has been documented relatively recently. Initial reports of its isolation from surface-sterilised healthy rice seeds date back to 2005 (6). Subsequent studies have expanded this observation with isolates recovered from roots, leaves, stems and panicles from both healthy and symptomatic tissues (7-10). One of the interesting findings in this context is the identification of *P. ananatis* as a minor clade associated with rice. This clade was initially recognized with only few genomes, but subsequent analysis from other groups have also supported the presence of the minor clade (11, 12). This finding is particularly important because *P. ananatis* has also been reported as a predominant core, vertically transmitted rice seed endophyte with plant growth promotion and protection properties (13). Compared with the major clade, the members of the minor clade exhibited a relatively smaller genome size, the absence of the HiVir operon, which is responsible for pantaphos toxin production that contributes to lesion development, and a higher number of pseudogenes, signatures reflecting the early stages of genome reduction (12, 14)

Collectively, these observations indicate that the rice-associated minor clade represents a distinct genomic and phylogenetic lineage within the *P. ananatis* population. However, its evolutionary history, population structure and taxonomic boundaries remain unresolved; hence, there is a need to investigate the clade and further details at the population level to understand its phylogenetic, taxonomic and genomic dynamics. Here, we used a high-throughput culturomics-genomics framework—isolating, sequencing, and analysing a large collection of strains—and confirmed the existence, distinctness, and major population status of a predominantly rice-associated specialist lineage, alongside the generalist lineage, within *P. ananatis* at the population level. Genome-based taxonomic analysis of 80 isolates from this specialist lineage further demonstrated its distinct taxonomic status, as none of the isolates shared average nucleotide identity (ANI) or digital DNA–DNA hybridization (dDDH) values above the species delineation threshold with the *P. ananatis* type strain. Across the population, members of this lineage are characterized by the absence of the HiVir locus and a relatively smaller genome size, while characterization of representative reference strains revealed a high number of unique genes, and a distinct biochemical profile. Moreover, the genomically validated *P. ananatis* isolates reported as core vertically transmitted rice seed endophytes also belong to the minor clade supporting the adaptation and association to rice. Accordingly, we propose *P. khushii* sp. nov. for the members of this predominantly rice-associated specialist lineage. Overall, this study and previous studies on *X. sontii* (15) highlight the critical need for precision taxonomic resolution to establish the identity of key members of a host microbiome.

## Materials and methods

### Targeted culturomics of *Pantoea ananatis* strain from healthy rice seeds

Rice seeds of Black Bora rice and Basmati 1121 were collected from a farmer’s field in Kakojan, Jorhat, Assam, and Brahmjit, Hoshiarpur, Punjab, India. For bacterial isolation, 5 g of seeds were crushed in 0.85% NaCl solution with a sterile mortar and pestle, then suspended in 50 ml saline, as described by (16). Seed suspensions were incubated for 2 hours at either 4°C or 28°C. We prepared serial dilutions up to 10^−6^ and spread-plated samples from each dilution in triplicate onto three growth media: Nutrient Agar (NA), Peptone Sucrose Agar (PSA), and Tryptic Soy Agar. All plates were incubated at 28 °C, and monitored for up to 4 days.

### Genome sequencing, assembly, and analysis of isolated *Pantoea* strains

The ZR Fungal/Bacterial DNA Isolation Kit (Zymo Research) was used to isolate genomic DNA from bacterial cultures that had been revived from −80°C glycerol stocks. A NanoDrop spectrophotometer (Thermo Scientific) was used to evaluate the purity of the DNA. The Illumina NovaSeq 600 platform (Strand Life Sciences, Bengaluru) was used for whole-genome sequencing, producing paired-end reads. FastQC v0.11.9 (https://qubeshub.org/resources/fastqc), was used to evaluate the raw read quality, and Trim Galore v0.6.7 was used to eliminate low-quality reads and adapters (17). SPAdes v3.15.5 (18) and was used to assemble the trimmed reads de novo, and QUAST v5.0.2 (19). was used to assess the assembly statistics. CheckM v1.2.2 was used to quantify contamination and genome completeness (20). Draft genomes were submitted to NCBI GenBank and genome annotation was done using the NCBI Prokaryotic Genome Annotation Pipeline. (https://www.ncbi.nlm.nih.gov/genome/annotation_prok/).

### Phylo–taxogenomics analysis of *Pantoea* strains

To establish the phylogenomic placement of our isolates, representative *Pantoea* genomes were downloaded from NCBI GenBank and annotated with Prokka v1.14.6 (21). Core genes were aligned using Roary v3.13.0 (22) with default settings. and a maximum-likelihood tree was inferred in RAxML v8.2.12 (GTRGAMMA model; 1,000 bootstrap replicates). Overall genome relatedness indices were determined by calculating pairwise BLAST-based average nucleotide identity (ANIb) on the JSpeciesWS web server (23) and OrthoANI values in USEARCH v11.0.66 (24). and digital DNA–DNA hybridization (dDDH) values via formula 2 of the GGDC v3.0 web server (25).

### TYGS-based Phylogeny of rice-associated *Pantoea* strains

The genomes of the rice-associated clade *Pantoea* strains were submitted to the Type (Strain) Genome Server for whole-genome-based taxonomic analysis. The server infers a phylogeny using the Genome BLAST Distance Phylogeny (GBDP) approach, in which intergenomic distances are calculated with the distance formula d5 (26-28).

### Pangenome profile and virulence factors

Core and accessory gene content of the closely related species of *P. ananatis* strains and reference strains was identified using Roary v3.13.0 (22) with an identity threshold of (90%), based on Prokka annotated GFF files. Gene family counts (core, strain-specific) were extracted using the Roary data and visualized as a flower plot using custom R scripts in RStudio (29). Protein sequences of known virulence-associated genes were retrieved from NCBI using their locus tags. The HiVir operon sequences were extracted from the genome of *P. ananatis* strain PP105 (NCBI accession number: JBYHZO000000000). These sequences were used as queries in tBLASTn v2.12.0+ searches against the genomes of the rice-associated *P. ananatis* strains and the reference strains. Hits were retained when they showed more than 40% amino acid identity and more than 60% query coverage. Presence/absence patterns were visualized as a heatmap using TBtools v1.108 (30).

### Transmission electron microscopy

Strain PPLB26-80^T^ was grown on Nutrient Agar (NA), then cultured overnight in Nutrient Broth (NB) at 28°C with shaking at 180 rpm. Bacterial Cells were collected by centrifugation at 2000 rpm for 10 minutes, washed twice with phosphate-buffered saline (PBS), and resuspended in PBS. A drop of the bacterial culture was applied to a carbon-coated grid, allowed to adhere for 15 minutes and then negatively stained with 2% phosphotungstic acid for 30 seconds. The air-dried grid was observed using a JEM-2100 transmission electron microscope (JEOL, Tokyo, Japan) at an accelerating voltage of 200 kV.

### Biochemical Profiling

The biochemical profiling of strain PPLB26-80^T^ was done with the BIOLOG GEN III microplate system (Biolog Inc., USA) according to Protocol A. Aliquots (100 µl) of the bacterial culture were loaded into each well of the Biolog MicroPlate, followed by incubation at 28°C. To confirm repeatability, three independent assays were conducted on separate days. Readings were recorded at 24, 48, and 72 hours of incubation using an OmniLog reader, and data were interpreted with OmniLog software. Only clear positive or negative (±) reactions were considered valid for analysis. The results at 24 hours were the most consistent among the recorded time points.

## Results

### Isolation, identification and genome sequencing of *Pantoea ananatis* from rice seeds

We carried out a targeted isolation of *Pantoea ananatis* from healthy rice seeds collected from diverse locations of India. Initial identification based on colony morphology and MALDI-TOF MS using the VITEK MS system (bioMérieux) placed 23 strains in the genus *Pantoea ananatis*. These strains were then chosen for whole-genome sequencing analysis on the Illumina platform. In addition, two *P. ananatis* strains procured from rice seeds, LMG2101 and LMG21021, were obtained from the Belgian Co-ordinated Collections of Micro-organisms (BCCM) and sequenced for comparison. The strains metadata and genome assembly statistics, are detailed in **(Table 1)**.

**Table 1.** Genome sequencing, assembly statistics, and metadata of a *Pantoea* strain from healthy rice seeds submitted to NCBI under BioProject PRJNA1555990.

| Strain name | Genome size (bp) | GC content (%) | contigs | Completeness (%) | Contamination (%) | Coverage (x) | Year | Geographic location |
|---|---|---|---|---|---|---|---|---|
| BRS-10 | 4650205 | 53.44 | 38 | 100 | 0.08 | 397 | 2025 | Assam, India |
| BRS-24 | 4779027 | 53.48 | 47 | 100 | 0.14 | 258 | 2025 | Assam, India |
| BRS-25 | 4649997 | 53.44 | 47 | 100 | 0.08 | 319 | 2025 | Assam, India |
| BRS-30 | 4648819 | 53.44 | 47 | 100 | 0.08 | 324 | 2025 | Assam, India |
| PPLB26-80 | 4835852 | 53.39 | 42 | 100 | 0.14 | 604 | 2026 | Punjab, India |
| PPLB26- 52 | 4871697 | 53.42 | 46 | 100 | 0.14 | 421 | 2026 | Punjab, India |
| PPLB26-76 | 4857457 | 53.63 | 82 | 100 | 0.14 | 477 | 2026 | Punjab, India |
| PPLB26-24 | 4732122 | 53.49 | 39 | 100 | 0.47 | 381 | 2026 | Punjab, India |
| PPLB26-50 | 4869544 | 53.42 | 50 | 100 | 0.14 | 388 | 2026 | Punjab, India |
| PPLB26-19 | 4879162 | 53.31 | 65 | 100 | 0.08 | 347 | 2026 | Punjab, India |
| PPLB26-04 | 4734394 | 53.48 | 54 | 100 | 0.08 | 347 | 2026 | Punjab, India |
| PPLB26-144 | 4695677 | 53.37 | 39 | 100 | 0.08 | 576 | 2026 | Punjab, India |
| PPLB26-321 | 4871172 | 53.42 | 46 | 100 | 0.14 | 392 | 2026 | Punjab, India |
| PPLB26-245 | 4715288 | 53.49 | 56 | 100 | 0.08 | 671 | 2026 | Punjab, India |
| PPLB26-34 | 4739236 | 53.51 | 55 | 100 | 0.08 | 681 | 2026 | Punjab, India |
| PPLB26-139 | 4756447 | 53.47 | 41 | 100 | 0.14 | 792 | 2026 | Punjab, India |
| PPLB26-103 | 4728053 | 53.46 | 46 | 100 | 0.08 | 675 | 2026 | Punjab, India |
| PPLB26-327 | 4769585 | 53.4 | 53 | 100 | 0.25 | 338 | 2026 | Punjab, India |
| PPLB26-124 | 4874276 | 53.38 | 42 | 100 | 0.55 | 383 | 2026 | Punjab, India |
| PPLB26-43 | 4742395 | 53.51 | 62 | 100 | 0.08 | 757 | 2026 | Punjab, India |
| PPLB26-133 | 4991563 | 53.35 | 47 | 100 | 0.30 | 598 | 2026 | Punjab, India |
| LMG2101 | 4825432 | 53.58 | 37 | 100 | 0.14 | 314 | 1965 | India |
| LMG20121 | 4701876 | 53.48 | 35 | 100 | 0.08 | 406 | 2001 | Jalajala, Philippines |

### Phylogenomic placement of isolated *Pantoea ananatis* strains

To place our isolates in the context of the wider *P. ananatis* population, we first assembled a genome dataset. A total of 316 genomes (of *Pantoea*, including type strains) were downloaded from the National Center for Biotechnology Information (NCBI) database. Duplicate entries were removed, and genome quality was assessed using CheckM. Genomes with completeness ≥97%, contamination ≤3%, and strain heterogeneity ≤50% were retained, resulting in 228 genomes. These were combined with the genomes of 23 rice-associated *P. ananatis* isolates from this study and the two rice-associated strains LMG 2101 and LMG 20121 procured from the Belgian Co-ordinated Collections of Micro-organisms (BCCM), giving a final dataset of 251 genomes. *P. ananatis* (LMG 2665^T^) type strain was also obtained from BCCM and used as the reference type strain for phenotypic comparisons, while its publicly available genome was used for genome-based analyses. A maximum-likelihood phylogeny of this dataset was generated using RAxML with *P. allii* as the outgroup (252 genomes in total) **(Fig. 1; strains metadata in Supplementary Table S1)**. The population-based phylogeny using genome sequences revealed two major lineages. One, consisting of 80 strains, corresponds to the specialist lineage, comprising primarily rice-associated strains. The other strains corresponding to generalists formed another major lineage. The 80 rice-associated genomes, which include the strains isolated and sequenced in this study and publicly available genomes from rice, formed a distinct lineage separate from the remaining *P. ananatis* genomes. The 80 genomes also include *P. ananatis* strains reported as vertically transmitted rice seed endophytes with plant growth-promotion and protection functions (13).

**Figure 1.**
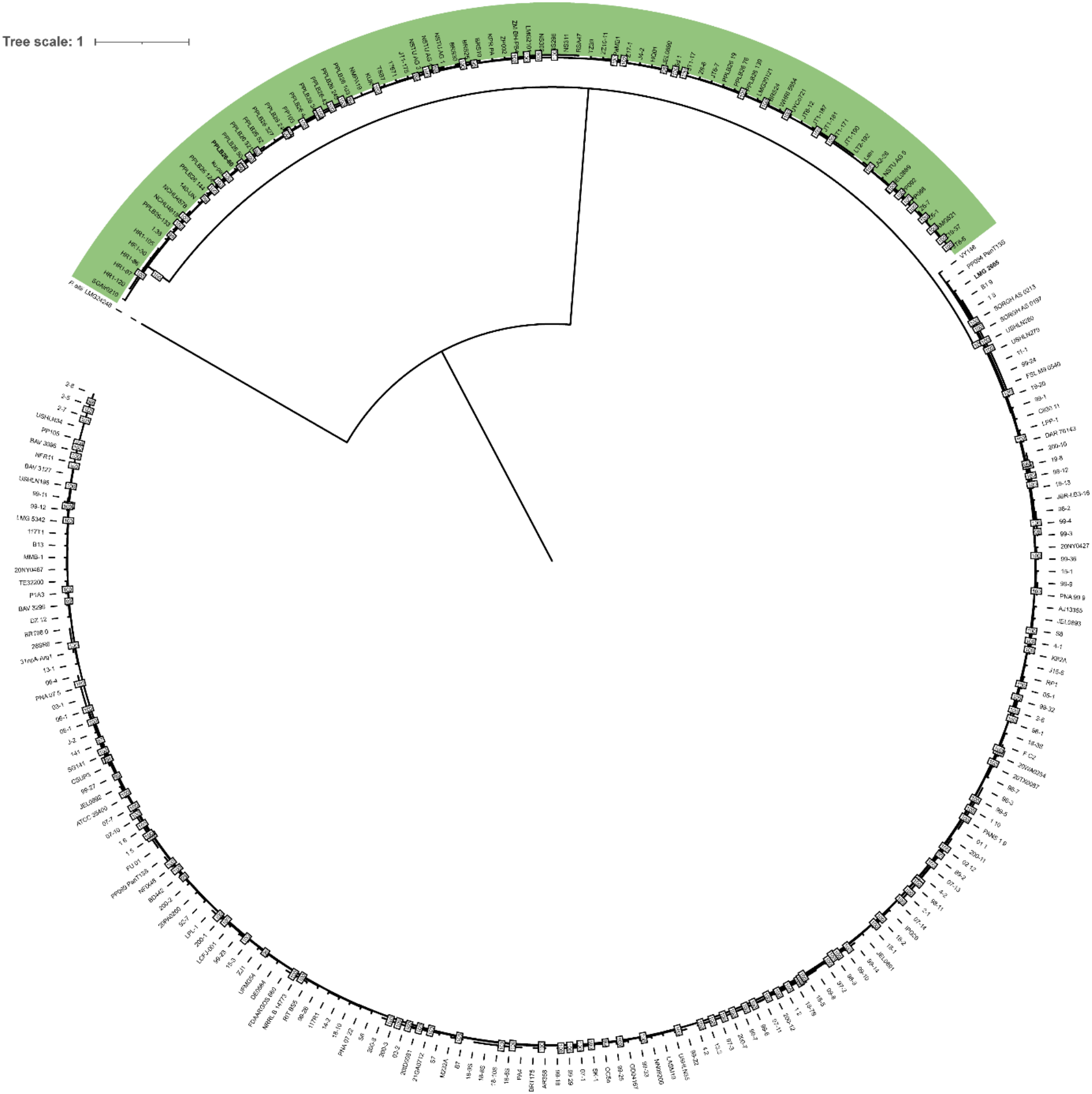
Phylogenomic placement of rice-associated *Pantoea ananatis* strains. Maximum-likelihood phylogeny of 252 *Pantoea* genomes (251 genomes + the *P. allii* outgroup). The tree is rooted with *P. allii*. The rice-associated clade (80 genomes), which includes the strains isolated in this study and publicly available rice genomes, is highlighted in green; PPLB26-80 is shown in bold, and the type strain LMG 2665^T^ is marked. Bootstrap values (≥90%) are shown at the nodes. Scale bar, (1) substitutions per site. Full strain metadata are given in Supplementary Table S1.

This result confirms the previously described rice-associated clade (12), but on a much larger genome set. Earlier studies were based on smaller set of genomes, whereas the inclusion of our isolates, together with publicly available genomes, enabled resolution of this lineage within a population of more than 250 genomes. The genome size of the specialist clade is (range: 4.551-5.35 Mb), average 4.82 Mb, while the genome size of the generalist clade is (range: 4.34-5.66 Mb), average 4.946 Mb. Hence, the large dataset also confirms the previous report that the genome of the specialist clade is relatively smaller than that of strains from the generalist clade.

### Genome-based taxonomy of strains from specialist clade

Genome-based species delineation analyses of all 80 strains from the specialist lineage were performed using OrthoANI, ANIb, and dDDH against the type strain genome of *P. ananatis* LMG 2665^T^ **(Table 2; Supplementary Table S2)**. The type strain LMG 2665^T^ showed very high relatedness to the genome of strains from generalist clade (dDDH 89.9-94.6%; OrthoANI 98.99–99.33 %, ANIb 98.29-99.95%) but lower relatedness to the rice-associated specialist clade (OrthoANI 96.37–96.86%, ANIb 95.83–96.30%, dDDH 69.8–71.6%) **(Table 2)**. However, all 80 strains displayed borderline or lower ANI or dDDH with the *P. ananatis* type strain. Not a single strain had ANI/dDDH values well above the cutoff with the type strain of *P. ananatis*, indicating their distinct taxonogenomic status. Similarly, none of the strains from the generalist lineage displayed ANI/dDDH values above the species cutoff with strains from the specialist clade **(Supplementary Table S4)**.

**Table 2.** Genome-based taxonomy of representative strains from specialist (PPLB26-80^T^) and generalist clades (LMG2665^T^).

|  | ***P. ananatis***<br>**(LMG 2665<sup>T</sup>)** |  |  | **PPLB26-80<sup>T</sup>** |  |  |
|  | **OrthoANI range (%)** | **ANIb range (%)** | **dDDH range (%)** | **OrthoANI range (%)** | **ANIb range (%)** | **dDDH range (%)** |
|---|---|---|---|---|---|---|
| **Rice-associated specialist clade** | 96.37–96.86 | 95.83–96.30 | 69.8–71.6 | 98.87–99.47 | 98.53–99.34 | 91.2–96.1 |
| **Generalist clade** | 98.99–99.33 | 98.29–99.95 | 89.9-94.6 | 96.17-96.75 | 95.74-96.24 | 67.3–71.2 |

This finding was also confirmed using the Type (Strain) Genome Server (TYGS), for whole-genome-based taxonomy that selects the closest type strains for each submitted genome and uses genome BLAST distance phylogeny (GBDP) distances, expressed as digital DNA–DNA hybridization (dDDH) values, to infer a phylogeny and delineate species (70% dDDH). Because TYGS accepts a maximum of 50 genomes per submission, the 80 genomes were analysed in two separate queries, each containing 40 genomes. In the resulting whole-genome phylogenies **(Fig. 2a and 2b)**, interestingly, ten strains formed a single species cluster that did not include any previously described *Pantoea* species, including *P. ananatis*, and were classified as members of a new species. One of the ten strains, i.e., PPLB26-80^T^, was therefore taken as the reference strain of this rice-associated specialist clade in the subsequent analyses.

**Figure 2.**
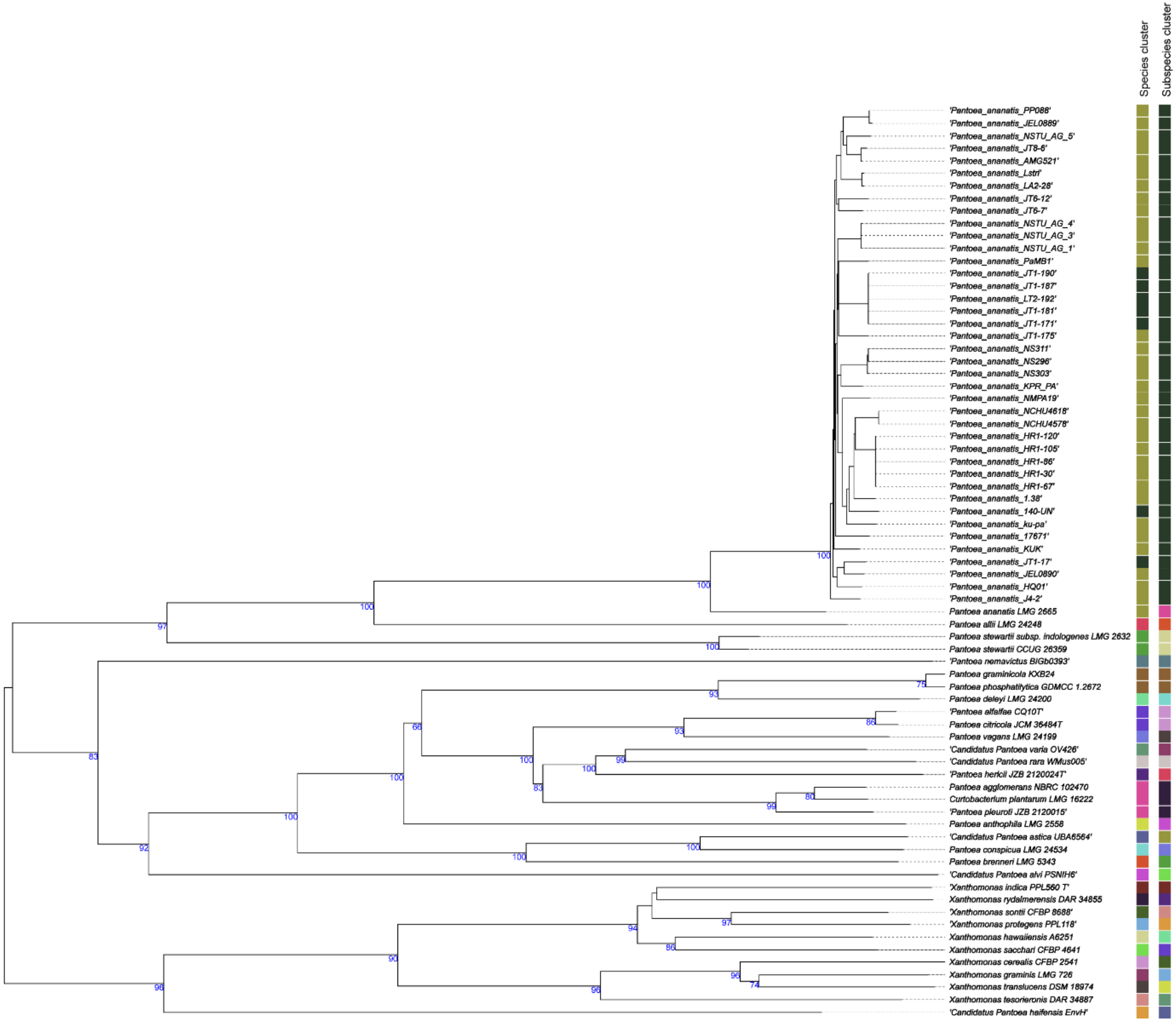
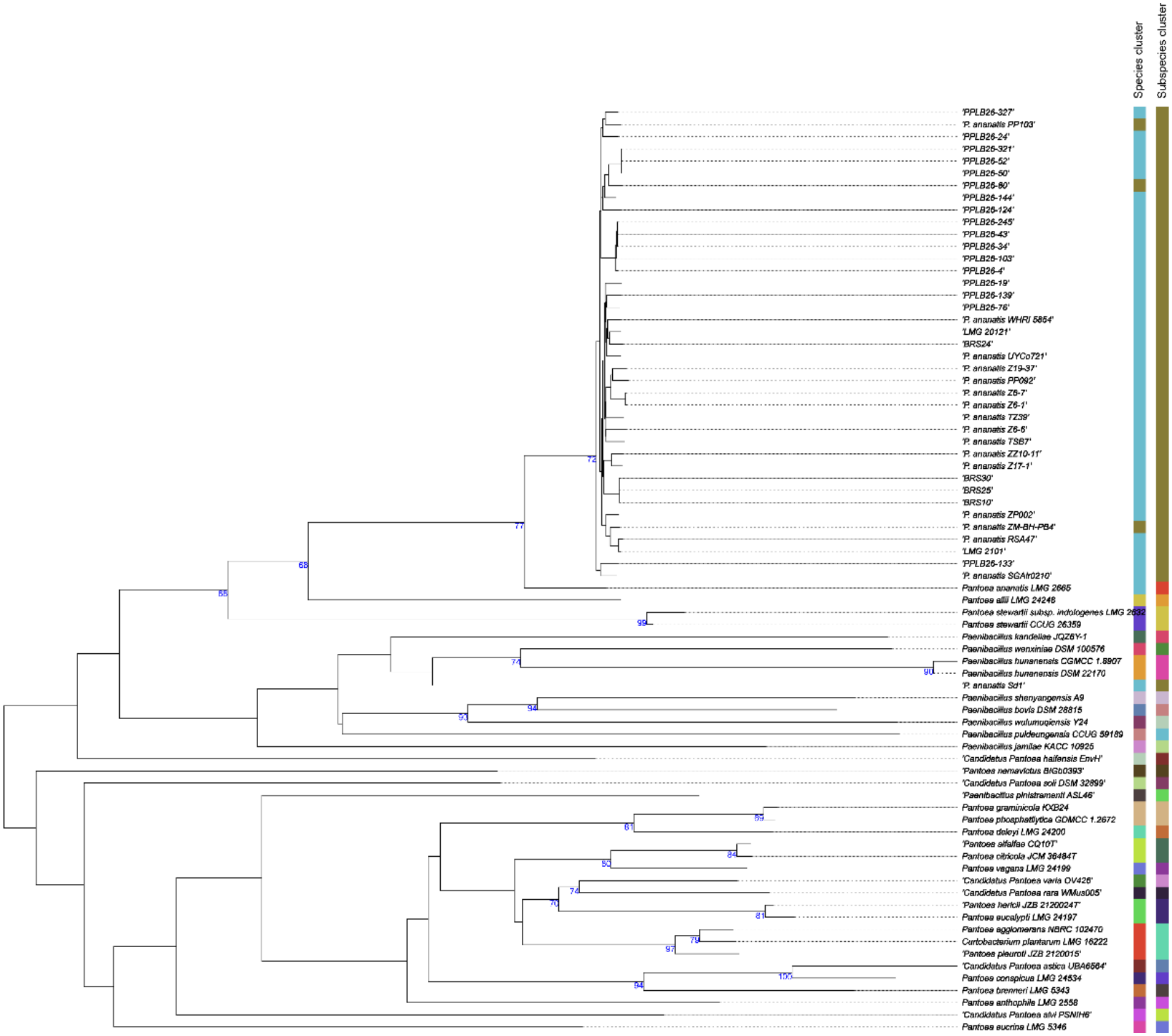
(a and b). Whole-genome taxonomic analysis of the specialist or rice-associated strains using the Type (Strain) Genome Server (TYGS). The 80 genomes were analyzed in two separate queries of 40 genomes each due to the server’s 50-genome limit. The trees were inferred with FastME v2.1.6.1 from Genome BLAST Distance Phylogeny (GBDP) distances calculated from genome sequences using the d5 distance formula. Branch lengths are scaled using the GBDP distance formula d5, and the numbers above the branches are GBDP pseudo-bootstrap support values greater than 60% from 100 replications. The trees were rooted at the midpoint. Coloured bars indicate species clusters and subspecies clusters. Ten strains, including PPLB26-80^T^, form a single species cluster that does not include any previously described *Pantoea* species. The *P. ananatis* type strain LMG 2665^T^.

### Pangenome and virulence gene analysis

To look at the gene content of the rice-associated lineage, we performed a comparative pangenome analysis of the representative strain PPLB26-80^T^ together with closely related species, including *P. ananatis, P. allii* and *P. stewartii* **(Fig. 3)**. PPLB26-80^T^ carried 833 strain-specific genes, a number comparable to that of *P. ananatis* (904) while closely related species *P. allii* had 2,512 and *P. stewartii* had 2,794 unique genes. Hence, 833 unique genes in PPLB26-80^T^ represent a substantial set of unique genes that may contribute to the adaptation of this lineage to rice. We further looked into the virulence factor, and we found the distribution of the HiVir cluster, a well-characterized virulence determinant of *P. ananatis* (14). Strikingly, the HiVir cluster was incomplete in all strains of the rice-associated clade even at the larger population level. The absence of this key virulence cluster, together with the phylogenomic separation from *P. ananatis* described above and high number of unique genes, suggests that the rice-associated lineage has evolved along a distinct, non-HiVir-dependent path, consistent with a specialized association with rice host and the specialist lifestyle of the members.

**Figure 3.**
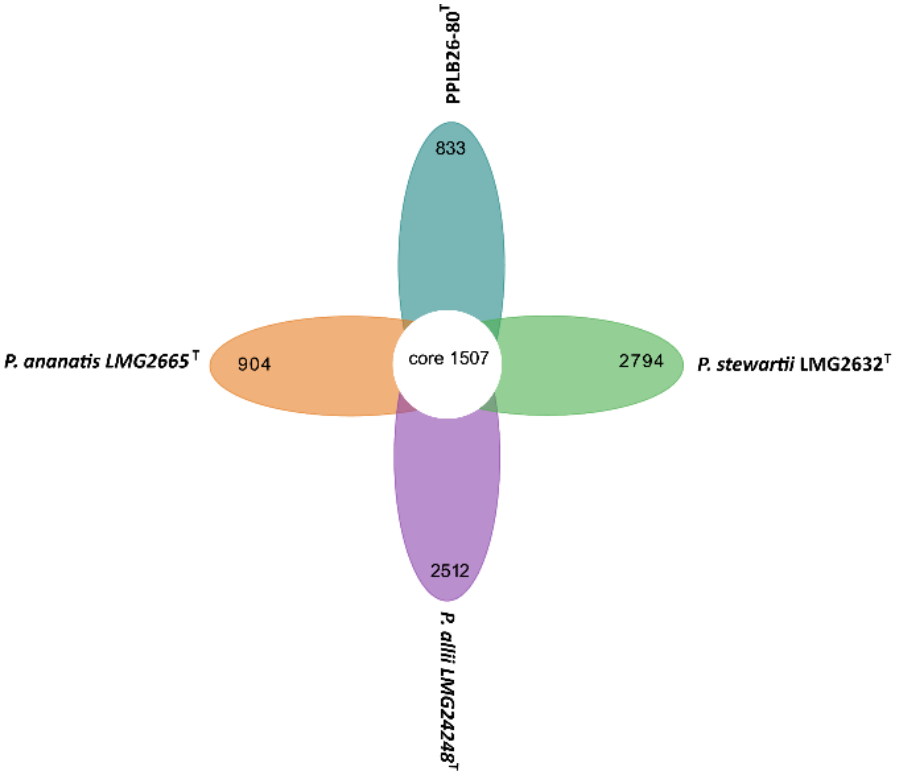
Pangenome of PPLB26-80^T^ compared with closely related *Pantoea* species. Flower plot of the pangenome of PPLB26-80 and the closely related species *P. ananatis, P. allii* and *P. stewartii*, calculated. The central number shows the core gene clusters (1507), and each petal shows the number of strain-specific (unique) gene clusters.

### Morphological and Biochemical Characterisation

After 24 h incubation at 28 °C on nutrient agar, colonies of PPLB26-80^T^ were yellow, while the type strain LMG 2665^T^ produced pale whitish yellow colonies. TEM image observations indicate that cells of the rice-associated specialist strain PPLB26-80^T^ were rod-shaped **(Fig. 4)**. Biochemical characterization was carried out using the Biolog GEN III Micro Plates (94 assays) for carbon source utilization and chemical sensitivity. PPLB26-80^T^ was able to utilize dextrin, D-cellobiose, N-acetyl-D-glucosamine, D-maltose, D-raffinose, myo-inositol, α-D-lactose, D-melibiose, N-acetyl-β-D-mannosamine, glycerol, D-galactose, D-mannose, α-D-glucose, D-fructose, D-fucose, D-arabitol, L-serine, D-fructose-6-phosphate, L-alanine, D-glucose-6-phosphate, L-arginine, glycyl-L-proline, L-glutamic acid, L-aspartic acid, pectin, mucic acid, quinic acid, D-gluconic acid, D-saccharic acid, citric acid, L-lactic acid, D-galacturonic acid, L-galactonic acid lactone, L-malic acid, acetic acid, methyl pyruvate, and formic acid. PPLB26-80^T^ was resistant to rifamycin SV, vancomycin, guanidine HCl, tetrazolium blue, tetrazolium violet and Niaproof 4. The strain showed growth at pH 5 and 6, with 1% and 4% NaCl, and with 1% sodium lactate, and borderline growth with 8% NaCl. The complete biochemical profile of PPLB26-80^T^ and *P. ananatis* LMG2665^T^ is given in **(Supplementary Table S5)**. The Biolog GEN III profile of strain PPLB26-80^T^ was evaluated against the *P. ananatis* (LMG 2665^T^) under the same conditions, and with the published profile of *P. allii* **(Table 3)**. Of the 94 assays, 74 (79%) gave identical results in PPLB26-80^T^ and LMG2665^T^, and 20 differed. Six differences were clear-cut, with PPLB26-80^T^ positive and LMG2665^T^ negative: utilization of D-maltose, D-mannose, D-fucose, N-acetyl-β-D-mannosamine, L-arginine and methyl pyruvate. The other 14 involved variable or borderline reactions, including better growth of PPLB26-80^T^ at pH 5 and with 4% and 8% NaCl. Compared with the published profile of *P. allii*, PPLB26-80^T^ did not utilize D-trehalose, β-methyl-D-glucoside or Tween 40, all of which are utilized by *P. allii*. The differences in carbon-source utilization further strongly support the difference in the lifestyle and also for the separation of PPLB26-80^T^ from *P. ananatis*.

**Table 3.** Differential phenotypic characteristics of strain PPLB26-80^T^, *P. ananatis* LMG2665^T^ and *P. allii* LMG24248^T^ (+ positive; − negative; V variable; BD borderline; ND not determined or not reported. For pH and NaCl, + means growth.)

| **Characteristic** | **PPLB26-80** | ***P. ananatis* LMG2665<sup>T</sup>** | ***P. allii* LMG24248<sup>T</sup>** |
|---|---|---|---|
| D-Maltose | + | − | + |
| D-Mannose | + | − | + |
| Methyl pyruvate | + | − | + |
| D-Fucose | + | − | ND |
| N-Acetyl-β-D-mannosamine | + | − | ND |
| L-Arginine | + | − | ND |
| Gentiobiose | V | − | + |
| D-Malic acid | V | − | + |
| Bromo-succinic acid | V | − | + |
| D-Salicin | V | − | ND |
| D-Melibiose | + | BD | + |
| D-Fructose | + | BD | + |
| L-Malic acid | + | V | + |
| D-Mannitol | − | BD | + |
| Sucrose | BD | + | + |
| L-Rhamnose | V | + | + |
| D-Glucuronic acid | V | + | + |
| Growth at pH 5 | + | BD | ND |
| Growth with 4% NaCl | + | BD | ND |
| Growth with 8% NaCl | BD | − | ND |
| D-Trehalose | − | − | + |
| β-Methyl-D-glucoside | − | − | + |
| Tween 40 | − | − | + |

**Figure 4.**
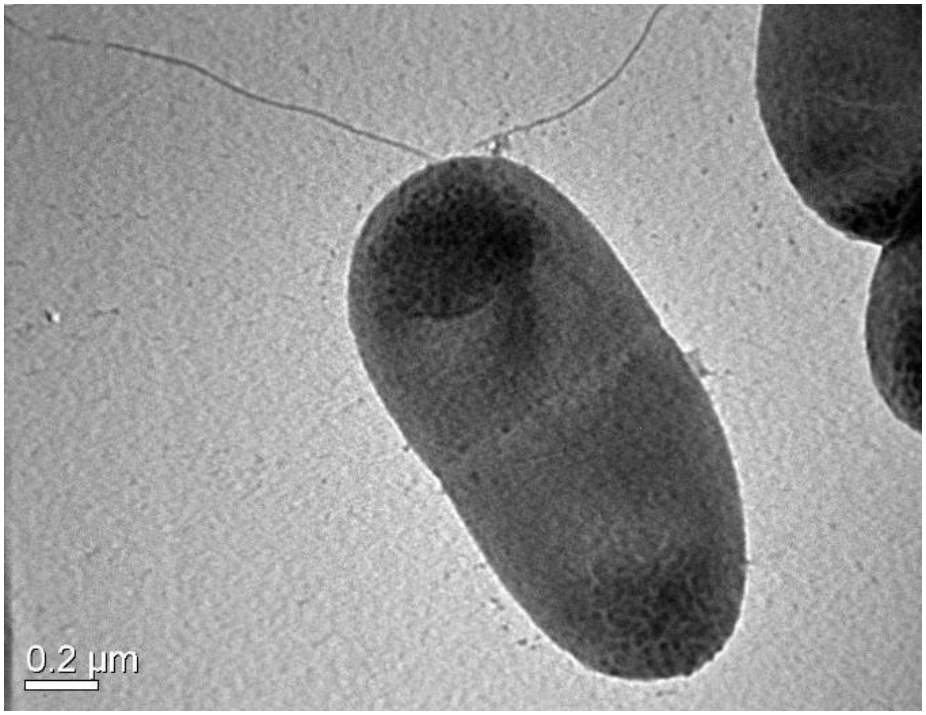
Cell morphology of PPLB26-80^T^. Transmission electron micrograph of PPLB26-80^T^ cell. Scale bar, 0.2 µm.

## Discussion

Earlier several studies have revealed existence of a minor clade of *P. ananatis* strains mostly isolated from rice (12). Our study highlights the importance of large population data in understanding such ecologically unique clades. With reducing costs and improved bioinformatic tools, a culturomics-genomics-based approach is plausible and warranted in such situations. Our studies fill the gap by isolating and sequencing the genomes of *P. ananatis* strains using high-throughput targeted culturomics from this lineage and further establish the existence of a lineage of *P. ananatis* corresponding to specialists or rice-associated strains. Our study also enabled us to confirm that the genome is reduced in size and lacks the HiVir locus at the population level in the lineage consisting of specialized strains.

While population data allowed us to establish a distinct and major lineage status of rice-associated strains, the study also allowed us to carefully look into the taxonomic status of the lineage consisting of 80 isolates using multiple genomic indices for taxonomic delineation. Without exception, all the 80 isolates displayed borderline value of ANI and dDDH with the type strain of *P. ananatis*. In fact, many isolates were clearly identified as novel species in TYGS server.

The representative strain of the rice-associated lineage contained nearly 800 unique genes that were absent from the representative strain of the generalist lineage, further reiterating the distinct species status. In addition, none of the strains from the generalist lineage displayed ANI and dDDH values above the conventional species-delineation thresholds in comparison with the representative strain PPLB26-80^T^ from the rice associated lineage. Similarly, all the 80 strains from the rice associated lineage showed borderline ANI and dDDH values when compared to the *P. ananatis* LMG 2665^T^, which belongs to the generalist clade. Collectively, these results support the recognition of the rice-associated lineage as a distinct species within the population of *P. ananatis*.

Such an integrated culturomics-genomics based approach provided phylogenomic and taxonomic insights into the *P. ananatis* population and led us to investigate further differences in biochemical features among the two clades. Not surprisingly, and supporting the specialist and generalist lifestyle of the members of the two clades, the BIOLOG profiling revealed significant differences in representative strain of the specialist lineage and type strain from generalist lineage in number of features that include sugars like mannose and maltose.

Considering previous reports of members of the specialist clade as predominant core rice seed transmitted endophyte (13), correctly, establishing the species status and using the right strain or isolate is essential for future systematic molecular genetic investigation to determine the important trait of vertical transmission in a staple food crop as part of healthy microbiome or originating from diseased microbiome (31). It is pertinent to note that in a previously published study, we also clarified the taxonomic status of another reported core rice seed endophyte, identifying it as *Xanthomonas sontii* rather than *Xanthomonas sacchari* (15). These two examples show the importance of careful taxonomic investigation of bacterial strains with beneficial traits and key members of the host microbiome, using multiple genome-based taxonomic criteria and, more importantly, establishing the distinction using high-throughput culturomics enabled large population genomic data and investigation.

### Description of *Pantoea khushii* sp. nov

*Pantoea khushii* (khush’i.i. N.L. gen. masc. n. *khushii*, of Khush, named in honour of Dr. Gurdev Singh Khush, an eminent rice geneticist and breeder), in recognition of his outstanding contributions to rice genetics and the development of high-yielding, disease- and insect-resistant rice varieties that contributed significantly to global food security.

The type strain form yellow colored colonies on Nutrient Agar after 24 hours at 28 °C. Cells are rod-shaped and possess flagella. This Gram-negative species belongs to the genus Pantoea. The type strain grows well at pH 5 and 6 with 1% or 4% NaCl and 1% sodium lactate, and shows borderline growth with 8% NaCl. It shows the metabolism of D-cellobiose, dextrin, D-maltose, D-raffinose, α-D-lactose, myo-inositol, N-acetyl-D-glucosamine, D-melibiose, N-acetyl-β-D-mannosamine, α-D-glucose, D-fructose, D-mannose, D-fucose, D-galactose, D-arabitol, glycerol, glycyl-L-proline, D-fructose-6-phosphate, L-aspartic acid, D-glucose-6-phosphate, L-arginine, L-glutamic acid, L-alanine, L-serine, pectin, D-gluconic acid, D-galacturonic acid, quinic acid, L-galactonic acid lactone, mucic acid, methyl pyruvate, D-saccharic acid, L-lactic acid, L-malic acid, citric acid, acetic acid and formic acid. The type strain has a genome size of approximately 4.84 Mb and a G+C content of 53.39 mol%.

The type strain, PPLB26-80^T^ (= MTCC14101^T^ = NCPPB 4838^T^ = ICMP 26361^T^), was isolated from healthy rice seeds collected in Punjab, India.

## Acknowledgements

We acknowledge the Department of Science and Technology for – INSPIRE fellowship to AS and AD. The authors acknowledge financial support from the institutional project ULIP-MLP002626, entitled “Community genomic-based insights into adaptation of *Xanthomonas* to rice and its micro-habitat.”

## Author contributions

AS: Investigation, strains isolation, identification, characterization, genome sequencing, formal analysis, and writing – original draft. AD: Strain characterization, Formal analysis and writing – original draft. S: Formal analysis. PBP: Conceptualization, study design, supervision, funding acquisition, and writing – review & editing.

## Data availability

Whole-genome sequences of isolated strains are submitted to NCBI under BIOPROJECT PRJNA1555990.

## Funding

This work was funded by the institutional project ULIP-MLP002626, entitled “Community genomic-based insights into adaptation of *Xanthomonas* to rice and its micro-habitat.”

## Conflict of interest

The authors declare no conflict of interest.

## Notes

### Competing Interest Statement

The authors have declared no competing interest.

