## Supplementary Table S2 for "Discovery of a cryptic species of *Pantoae* adapted to rice"

Supplementary Table S2: Genome relatedness (OrthoANI, ANIb and dDDH) of the *P. ananatis* type strain LMG 2665ᵀ to genomes of the rice-associated specialist clade.

| **Sl No** | **Strain Name** | **dDDH** | **OrthoANI/ANIb** |
| --- | --- | --- | --- |
| 1 | PPLB26-80^T^ | 69.9 | 96.51/96 |
| 2 | BRS10 | 71.2 | 96.73/96.18 |
| 3 | BRS24 | 70.7 | 96.59/96.14 |
| 4 | BRS25 | 71.1 | 96.61/96.18 |
| 5 | BRS30 | 71.1 | 96.68/96.18 |
| 6 | LMG20121 | 71.1 | 96.68/96.2 |
| 7 | LMG2101 | 70.2 | 96.49/95.96 |
| 8 | 1.38 | 70.5 | 96.65/96.16 |
| 9 | 140-UN | 70 | 96.60/96.1 |
| 10 | 17671 | 70.4 | 96.63/96.08 |
| 11 | AMG521 | 70.4 | 96.54/96.06 |
| 12 | HQ01 | 71.1 | 96.64/96.28 |
| 13 | HR1-105 | 71.4 | 96.78/96.29 |
| 14 | HR1-120 | 71.4 | 96.76/96.29 |
| 15 | HR1-30 | 71.4 | 96.81/96.29 |
| 16 | HR1-67 | 71.4 | 96.76/96.29 |
| 17 | HR1-86 | 71.4 | 96.75/96.29 |
| 18 | J4-2 | 71 | 96.65/96.14 |
| 19 | JEL0889 | 70.2 | 96.68/96.14 |
| 20 | JEL0890 | 70.8 | 96.59/96.07 |
| 21 | JT1-171 | 70 | 96.43/95.83 |
| 22 | JT1-175 | 70.7 | 96.65/96.17 |
| 23 | JT1-17 | 70 | 96.40/95.89 |
| 24 | JT1-181 | 69.9 | 96.37/95.83 |
| 25 | JT1-187 | 70 | 96.42/95.83 |
| 26 | JT1-190 | 70 | 96.39/95.84 |
| 27 | JT6-12 | 70.4 | 96.48/96.02 |
| 28 | JT6-7 | 70.6 | 96.57/96.16 |
| 29 | JT8-6 | 70.9 | 96.70/96.17 |
| 30 | KPR_PA | 70.9 | 96.71/96.18 |
| 31 | KUK | 71 | 96.72/96.24 |
| 32 | ku-pa | 71.2 | 96.66/96.21 |
| 33 | LA2-28 | 70.8 | 96.63/96.16 |
| 34 | Lstri | 70.8 | 96.61/96.18 |
| 35 | LT2-192 | 70 | 96.40/95.83 |
| 36 | NCHU4578 | 71.6 | 96.86/96.3 |
| 37 | NCHU4618 | 71.6 | 96.79/96.3 |
| 38 | NMPA19 | 70.7 | 96.54/96.1 |
| 39 | NS296 | 70.6 | 96.55/96.08 |
| 40 | NS303 | 70.5 | 96.63/96.07 |
| 41 | NS311 | 70.9 | 96.71/96.12 |
| 42 | NSTU_AG_1 | 71.2 | 96.68/96.21 |
| 43 | NSTU_AG_3 | 71.2 | 96.73/96.23 |
| 44 | NSTU_AG_4 | 71.2 | 96.72/96.22 |
| 45 | NSTU_AG_5 | 70.1 | 96.41/96.01 |
| 46 | PaMB1 | 71 | 96.71/96.21 |
| 47 | PP088 | 70.5 | 96.59/96.18 |
| 48 | PP092 | 70.5 | 96.59/96.18 |
| 49 | PP103 | 69.8 | 96.38/95.88 |
| 50 | RSA47 | 70.5 | 96.56/96.07 |
| 51 | Sd_1 | 70.8 | 96.58/96.09 |
| 52 | SGAir0210 | 71.2 | 96.74/96.26 |
| 53 | TSB7 | 71 | 96.67/96.2 |
| 54 | TZ39 | 70.8 | 96.62/96.13 |
| 55 | UYCo721 | 71.1 | 96.64/96.2 |
| 56 | WHRI_5854 | 70.8 | 96.59/96.1 |
| 57 | Z17-1 | 70.3 | 96.62/96.04 |
| 58 | Z19-37 | 70.9 | 96.56/96.17 |
| 59 | Z6-6 | 70.9 | 96.61/96.18 |
| 60 | Z6-7 | 71.5 | 96.67/96.01 |
| 61 | Z6-1 | 71 | 96.7/96.18 |
| 62 | ZM-BH-PB4 | 69.8 | 96.42/95.91 |
| 63 | ZP002 | 71.2 | 96.78/96.19 |
| 64 | ZZ10-11 | 70.7 | 96.59/96.16 |
| 65 | PPLB26-103 | 70.9 | 96.57/96.15 |
| 66 | PPLB26-124 | 70.7 | 96.61/96.16 |
| 67 | PPLB26-133 | 70.6 | 96.59/96.12 |
| 68 | PPLB26-139 | 70.5 | 96.49/95.98 |
| 69 | PPLB26-144 | 70.7 | 96.59/96.08 |
| 70 | PPLB26-19 | 70.2 | 96.61/96.01 |
| 71 | PPLB26-245 | 70.9 | 96.56/96.18 |
| 72 | PPLB26-24 | 70.4 | 96.56/96.03 |
| 73 | PPLB26-321 | 70.1 | 96.58/95.98 |
| 74 | PPLB26-327 | 71.1 | 96.57/96.21 |
| 75 | PPLB26-34 | 70.9 | 96.69/96.14 |
| 76 | PPLB26-43 | 70.9 | 96.57/96.16 |
| 77 | PPLB26-50 | 70.1 | 96.54/95.98 |
| 78 | PPLB26-4 | 70.7 | 96.54/96.16 |
| 79 | PPLB26-52 | 70.1 | 96.60/95.99 |
| 80 | PPLB26-76 | 70.3 | 96.47/95.99 |
