## Supplementary Table S3 for "Discovery of a cryptic species of *Pantoae* adapted to rice"

Supplementary Table S3: Genome relatedness (OrthoANI, ANIb and dDDH) of PPLB26-80ᵀ to genomes of the rice-associated specialist clade.

| **Sl No** | **Strain Name** | **dDDH** | **OrthoANI/ANIb** |
| --- | --- | --- | --- |
| 1 | BRS10 | 94.1 | 99.23/98.89 |
| 2 | BRS24 | 92.3 | 99.03/98.72 |
| 3 | BRS25 | 94.1 | 99.2/98.89 |
| 4 | BRS30 | 94.1 | 99.13/98.89 |
| 5 | LMG20121 | 93.5 | 99.17/98.86 |
| 6 | LMG2101 | 93 | 99.04/98.75 |
| 7 | 1.38 | 92.8 | 99.01/98.8 |
| 8 | 140-UN | 93.6 | 99.16/98.88 |
| 9 | 17671 | 91.8 | 98.92/98.6 |
| 10 | AMG521 | 92.4 | 99.08/98.74 |
| 11 | HQ01 | 92.4 | 99.04/98.77 |
| 12 | HR1-105 | 94 | 99.24/99.01 |
| 13 | HR1-120 | 94 | 99.24/99.01 |
| 14 | HR1-30 | 94 | 99.23/99.01 |
| 15 | HR1-67 | 94 | 99.24/99.01 |
| 16 | HR1-86 | 94 | 99.23/99.01 |
| 17 | J4-2 | 92.5 | 99.06/98.75 |
| 18 | JEL0889 | 91.2 | 98.87/98.58 |
| 19 | JEL0890 | 92.5 | 99.10/98.77 |
| 20 | JT1-171 | 92.5 | 98.96/98.6 |
| 21 | JT1-175 | 93.7 | 99.20/98.9 |
| 22 | JT1-17 | 91.8 | 98.98/98.58 |
| 23 | JT1-181 | 92.5 | 98.95/98.6 |
| 24 | JT1-187 | 92.5 | 98.96/98.6 |
| 25 | JT1-190 | 92.5 | 98.98/98.6 |
| 26 | JT6-12 | 92.3 | 98.95/98.69 |
| 27 | JT6-7 | 92.6 | 99.13/98.84 |
| 28 | JT8-6 | 92.8 | 99.17/98.84 |
| 29 | KPR_PA | 93.7 | 99.23/98.91 |
| 30 | KUK | 92.8 | 99.11/98.86 |
| 31 | ku-pa | 95 | 99.34/99.21 |
| 32 | LA2-28 | 92.9 | 99.18/98.82 |
| 33 | Lstri | 92.7 | 99.12/98.82 |
| 34 | LT2-192 | 92.5 | 98.96/95.6 |
| 35 | NCHU4578 | 93.8 | 99.21/99.01 |
| 36 | NCHU4618 | 93.8 | 99.21/99.02 |
| 37 | NMPA19 | 93.6 | 99.15/98.97 |
| 38 | NS296 | 93.6 | 99.16/98.85 |
| 39 | NS303 | 93.6 | 99.17/98.85 |
| 40 | NS311 | 93.6 | 99.19/98.85 |
| 41 | NSTU_AG_1 | 93.7 | 99.18/98.84 |
| 42 | NSTU_AG_3 | 93.7 | 99.19/98.83 |
| 43 | NSTU_AG_4 | 93.7 | 99.19/98.84 |
| 44 | NSTU_AG_5 | 92.1 | 99.1/98.87 |
| 45 | PaMB1 | 93.3 | 99.16/98.93 |
| 46 | PP088 | 91.6 | 98.91/98.62 |
| 47 | PP092 | 91.6 | 98.91/98.62 |
| 48 | PP103 | 94.1 | 99.19/98.89 |
| 49 | RSA47 | 93.5 | 99.15/98.85 |
| 50 | Sd_1 | 92.4 | 99.03/98.74 |
| 51 | SGAir0210 | 93.3 | 99.19/98.96 |
| 52 | TSB7 | 93.1 | 99.11/98.83 |
| 53 | TZ39 | 92.6 | 99.12/98.7 |
| 54 | UYCo721 | 93.5 | 99.13/98.88 |
| 55 | WHRI_5854 | 93.4 | 99.13/98.82 |
| 56 | Z17-1 | 92.9 | 99.09/98.83 |
| 57 | Z19-37 | 92.8 | 99.14/98.84 |
| 58 | Z6-6 | 92 | 98.99/98.85 |
| 59 | Z6-7 | 92.7 | 99.1/98.53 |
| 60 | Z6-1 | 92.6 | 99.13/98.82 |
| 61 | ZM-BH-PB4 | 94.5 | 99.24/98.97 |
| 62 | ZP002 | 94.2 | 99.22/98.94 |
| 63 | ZZ10-11 | 92.9 | 99.02/98.78 |
| 64 | PPLB26-103 | 94.7 | 99.30/99.09 |
| 65 | PPLB26-124 | 94.5 | 99.28/99.02 |
| 66 | PPLB26-133 | 92.9 | 99.04/99.86 |
| 67 | PPLB26-139 | 92.5 | 99.09/98.82 |
| 68 | PPLB26-144 | 95.5 | 99.37/99.21 |
| 69 | PPLB26-19 | 93.2 | 99.14/98.85 |
| 70 | PPLB26-245 | 94.2 | 99.32/99.11 |
| 71 | PPLB26-24 | 94.3 | 99.26/98.9 |
| 72 | PPLB26-321 | 96.1 | 99.47/99.34 |
| 73 | PPLB26-327 | 94.9 | 99.34/99.2 |
| 74 | PPLB26-34 | 94.6 | 99.34/99.09 |
| 75 | PPLB26-43 | 94.6 | 99.34/99.09 |
| 76 | PPLB26-50 | 96.1 | 99.43/99.33 |
| 77 | PPLB26-4 | 94.2 | 99.21/99.01 |
| 78 | PPLB26-52 | 96.1 | 99.47/99.34 |
| 79 | PPLB26-76 | 92.1 | 99.02/98.79 |
